# Time-resolved reversible systems responses to UV in a unicellular algal relative of land plants

**DOI:** 10.64898/2026.12.23.776317

**Authors:** Cäcilia F. Kunz, Julia von Steimker, Kilian Klages, Alisdair R. Fernie, Jan de Vries

## Abstract

Land plants emerged from a streptophyte algal progenitor that had to cope with the challenges of the terrestrial habitat, among them elevated and fluctuating ultraviolet (UV) radiation. Zygnematophyceae, the closest algal relatives of land plants, share with embryophytes homologous genes for perceiving environmental cues and transducing them into internal programmes, including light-signalling components from photoreceptors to transcriptional regulators and parts of the phenylpropanoid pathway. Whether these components are deployed in a coordinated, land plant-like manner upon UV exposure, and how such responses unfold over time, remains unknown. Here, we exposed the unicellular zygnematophyte *Mesotaenium endlicherianum* to UV in two time-course experiments spanning 5 and 14 days and tracked its responses at the levels of global gene expression, morphology, photophysiology and metabolome. UV caused rapid photoinhibition and extensive transcriptional reprogramming that reversed within two days after exposure ended, whereas daily exposure established a stable acclimated state. Across seven time points, UV repressed photosynthesis, carbohydrate metabolism and the cell cycle and induced homologues of land plant UV-B signalling, DNA repair, photoprotection and carotenoid and abscisic acid biosynthesis. Phenolic glycosides with flavonoid- and hydroxycinnamate-like signatures accumulated over two weeks, although *M. endlicherianum* lacks most canonical flavonoid enzymes. Together, our data show that a unicellular close algal relative of land plants mounts a temporally structured, multi-layered UV response that shares both signal input and acclimatory output with embryophytes, pointing to a UV acclimation programme that predates plant terrestrialization.

## INTRODUCTION

Land plants (embryophytes) deploy a hierarchical response system to environmental challenges^1^. About 500 million years ago, a streptophyte algal progenitor established a foothold on land, giving rise to the embryophytes that today make up the major share of the Earth’s biomass^2,3^. Life on land confronted this lineage with stressors that are rare or buffered in water including desiccation, rapid temperature shifts and high irradiance which encompasses not only excess photosynthetically active radiation (PAR) but also ultraviolet (UV) radiation^4^.

Phylogenomic analyses have consistently placed the Zygnematophyceae as the closest algal relatives of land plants^5–7^, and ancestral character state reconstructions suggest that their last common ancestor was unicellular^8–11^. At the same time, genomes of zygnematophytes and other streptophyte algae have revealed a wealth of land plant heritage genes, which code for components of phytohormone signalling, specialised metabolism, and environmental response cascades once thought to be unique to embryophytes^12–20^. Zygnematophyceae therefore combine streamlined bodies of filaments or even unicells (such as *Mesotaenium*) with much of the molecular chassis that land plants use to sense their environment and adjust their growth and physiology. Co-expression and network analyses across environmental gradients have shown that this chassis is not merely present but responsive: hub genes for light signalling, plastid–nucleus communication and kinase-mediated transduction are deployed under stress in zygnematophytes much as they are in land plants^21,22^.

UV radiation is a particularly instructive cue for asking how this chassis operates. It acts on two levels at once: as a damaging agent that causes DNA lesions, oxidative stress, and photoinhibition of photosystem II, and as an informational signal that land plants perceive through the UV-B photoreceptor UV RESISTANCE LOCUS 8 (UVR8) to initiate acclimation, including the induction of phenylpropanoid-derived sunscreen compounds and photoprotective mechanisms^23–27^. Homologues of genes for the phenylpropanoid pathway are present in streptophyte algae^28–31^, and semi-terrestrial zygnematophytes accumulate phenolic compounds and show ultrastructural and physiological changes under high irradiance^32–38^. Given that stress responses are inherently dynamic, unfolding from fast signalling over acclimation to the readjustment of growth and physiology, time-resolved data are needed to determine which parts of the response are shared with land plants and in what order they are deployed^39^.

Here, we leveraged *Mesotaenium endlicherianum*, a unicellular zygnematophyte with a sequenced genome^14^ and established functional genomic resources^21^, to track systems-level responses to UV over 5 and 14 days. By integrating transcriptional, physiological and metabolomic data in a time-resolved framework, we identify both conserved molecular players and their response logic and outline the temporal dynamics of the UV response programme in a unicellular algal sister of land plants.

## RESULTS AND DISCUSSION

### A phylogenetic and physiological framework for probing UV dynamics

Representatives of the closest algal relatives of land plants^6–8,10,40,41^ (Zygnematophyceae), including *Mesotaenium endlicherianum* SAG 12.97 (henceforth simply called “*Mesotaenium*”) used here, share a homologous chassis for environmental responses with land plants (Fig. 1a), which appears to extend to light-quality signalling^42^. Our phylogenetic evidence suggests that genetics of the UV-B response are conserved between *Mesotaenium* and land plants, including the photoreceptors UVR8 and phototropins (PHOT), the transducers ELONGATED HYPOCOTYL 5 (HY5)/HY5 HOMOLOG (HYH), SUPPRESSOR OF PHYA-105 (SPA) and calcium-dependent protein kinases (CDPK), and the classical UV marker PYRIDOXINE BIOSYNTHESIS (PDX) and more^42^ (Fig. 1b).

**Figure 1.**
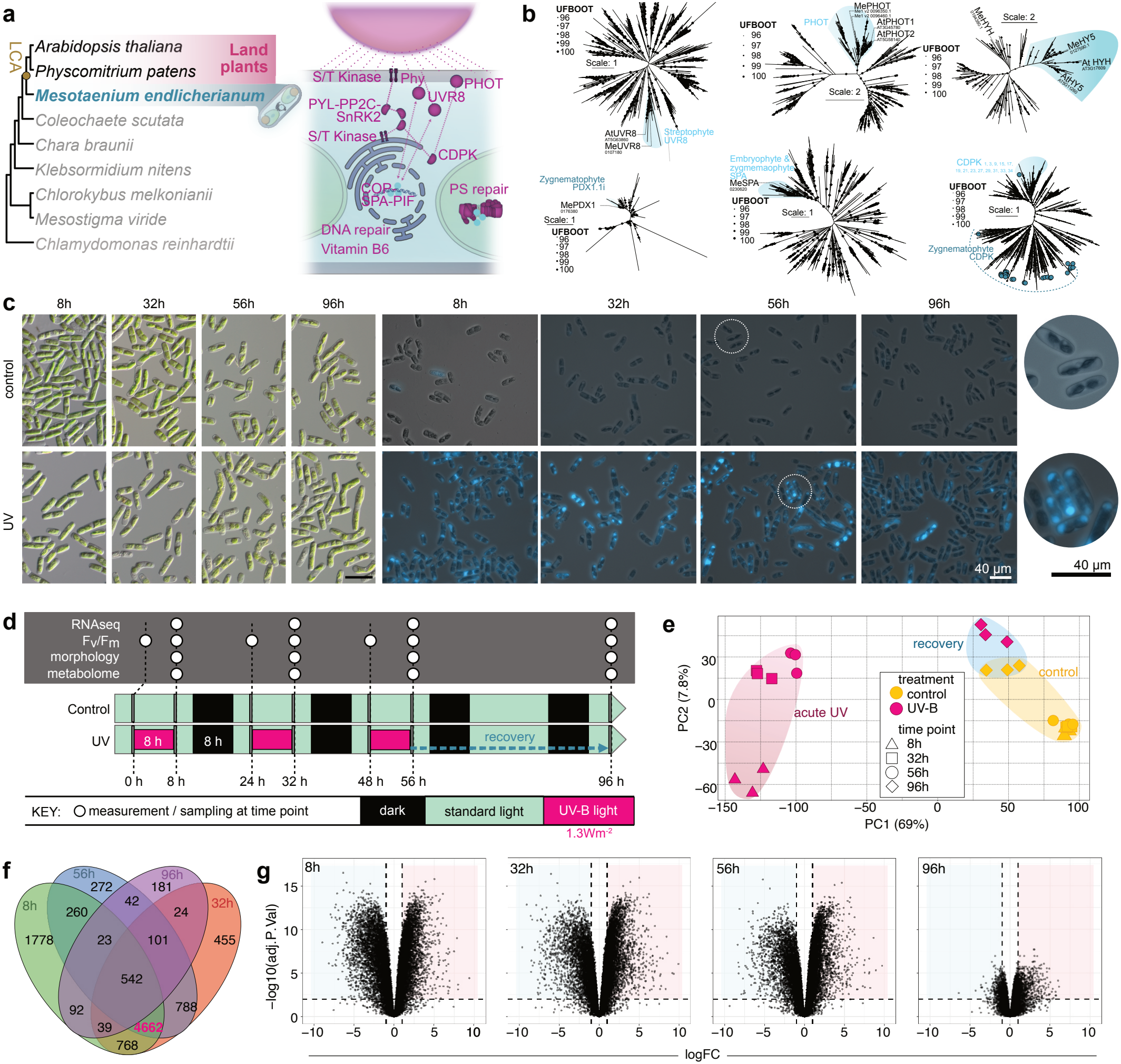
UV-B triggers a strong but reversible transcriptomic response in the zygnematophyte alga *Mesotaenium endlicherianum*. **(a)** Left, cladogram of selected Chloroplastida showing the position of *M. endlicherianum* (Zygnematophyceae) as part of the sister lineage to land plants (*Arabidopsis thaliana*, *Physcomitrium patens*); the golden dot marks the last common ancestor (LCA) of land plants and Zygnematophyceae. Right, schematic of a *Mesotaenium* cell summarising the light-signalling and photoprotection components examined here: photoreceptors (phytochrome, Phy; UVR8; phototropin, PHOT), calcium-dependent protein kinases (CDPK), serine/threonine (S/T) kinases, the PYL–PP2C–SnRK2 abscisic acid (ABA) signalling module, the COP–SPA–PIF module, DNA repair, vitamin B6 biosynthesis and photosystem (PS) repair. **(b)** Maximum-likelihood phylogenies of UVR8, PHOT, HY5/HYH, PDX1, SPA and CDPK proteins. Clades containing the *Mesotaenium* (Me) and *Arabidopsis* (At) orthologues are highlighted in blue (streptophyte UVR8; PHOT; HY5/HYH; zygnematophyte PDX1.1i; embryophyte and zygnematophyte SPA; zygnematophyte CDPK alongside *Arabidopsis* CPK1, 3, 9, 15, 17, 19, 21, 23, 27, 29, 31, 33 and 34). Circle size at nodes indicates ultrafast bootstrap (UFBOOT) support of 96–100; scale bars, tree scale is expected substitutions per site. **(c)** Brightfield (left) and autofluorescence (right) micrographs of control and UV-B-treated cells at 8, 32, 56 and 96 h. Dotted circles at 56 h mark the cells enlarged on the far right. Scale bars, 40 µm. **(d)** Experimental design. Cultures were grown under a light–dark regime (standard light, green; dark, black). UV-treated cultures received 1.3 W m⁻² UV-B (magenta) for 8 h on each of three consecutive days (0–8 h, 24–32 h and 48–56 h) and were then left to recover under standard light until 96 h (dashed arrow). Circles indicate sampling for RNA-seq, maximum quantum yield of PSII (Fᵥ/Fₘ), morphology and metabolome. **(e)** Principal component analysis of transcriptomes from control (yellow) and UV-B-treated (magenta) samples; symbols denote time points. Shaded areas group samples during acute UV-B exposure (8, 32 and 56 h), after recovery (96 h) and controls. PC1 and PC2 explain 69% and 7.8% of the variance. **(f)** Venn diagram of differentially expressed genes (DEGs; UV-B vs control) at 8, 32, 56 and 96 h; numbers give genes in each intersection; the 4,662 gene concertedly regulated under acute UV are highlighted in pink font. **(g)** Volcano plots of UV-B vs control at each time point. Dashed lines mark the thresholds of |log₂FC| = 1 and adjusted *P* = 0.01; shaded areas indicate down-regulated (blue) and up-regulated (red) genes. limma-voom with Benjamini–Hochberg correction.

Plant molecular stress responses are dynamic^39^, and UV triggers rapid responses in plants^23,24,43,44^. To capture these dynamics, we performed a time-series experiment. We cultivated *Mesotaenium* at 25 - 50 µmol photons m^-2^ s^-1^ (at a 16 h / 8h day/night cycle) for eight days and then transferred the cultures to the experimental set-up, where they received either 90 ± 10 µmol photons m^-2^ s^-1^ growth light alone (16 h/8 h light/dark) or growth light plus a daily 8-h dose of 1.3 W m^−2^ of ultraviolet (UV) radiation with a peak in the UV-B spectrum (at 311 nm and no UV-C; Supplementary Fig. S1) on three consecutive days, followed by two days of recovery under control light (Fig. 1d). *Mesotaenium* accumulates intracellular inclusions upon UV-B, the earliest of which are terminal vacuoles^31,45^. We traced phenotypic changes at 8, 32 and 56 h and, following recovery, at 96 h (Fig. 1c). Terminal vacuoles formed after the first UV treatment and chloroplasts appeared to retract, whereas in controls such vacuoles appeared only as the cells aged. Only UV-treated cells accumulated autofluorescent inclusions, both in terminal vacuoles and elsewhere in the cell (Fig. 1c).

To follow the molecular dynamics of this time course, we performed RNA-seq on biological triplicates at 8, 32 and 56 h (acute UV) and 96 h (recovery). Principal component analysis showed that transcriptomic profiles shifted immediately upon UV exposure, with a clear separation from controls along PC1 (69% of the variance) already at 8 h (Fig. 1e). After recovery, UV-treated and control samples grouped together at 96 h. Acute UV triggered 8,164, 7,379 and 6,690 differentially expressed genes (DEGs; UV vs control) at 8, 32 and 56 h, respectively; 4,662 DEGs were shared exclusively by these three time points and 542 by all four, and the number of DEGs dropped to 1,044 during recovery (Fig. 1f,g). Overall, this highlights the reversibility of the UV response at the transcriptomic level.

To scrutinise the reversibility of the UV response, we followed how far the transcriptomes of UV-treated cultures departed from those of controls across the time course (Extended Data Fig. 1a). The correlation between UV-treated and control transcriptomes was lowest at the end of the first UV period (Pearson *r* = 0.79) and rose only slightly over the second and third exposures (*r* = 0.80 and 0.84), while the number of DEGs declined from one exposure to the next (8,719, 7,460 and 6,702 at 8, 32 and 56 h, respectively; Extended Data Fig. 1b,c). Repeated doses therefore sustained the perturbation without deepening it. After two days of recovery, the correlation returned to *r* = 0.96 and the number of DEGs fell sharply to 1,245 (Extended Data Fig. 1b,c). In the principal component analysis, UV-treated samples moved back along PC1 to the position of the controls at 96 h. Both treatments shifted together along PC2, which probably reflects culture age rather than UV (Extended Data Fig. 1d). The same return was evident in six expression clusters that together capture the main temporal patterns of the 10,447 genes differentially expressed at one or more time points. Clusters 1, 3 and 5 were repressed by UV and clusters 2, 4 and 6 induced. In all six, the offset between UV and control profiles that had persisted through the three exposures (1.3–1.9 z-score units at 56 h) largely disappeared by 96 h (≤0.21 units in clusters 1–5 and 0.52 units in cluster 6; Extended Data Fig. 1e). UV-repressed and UV-induced genes thus recovered alike, indicating that the transcriptional programme triggered by UV is largely reversed once exposure ends.

### UV triggers reversible responses in photosynthesis and light signalling

Light serves plants both as the energy source for photosynthesis and as a key source of environmental information^42,46–49^. Whereas PAR (400–700 nm) determines the energy available for carbon fixation, light quality is detected at far lower fluences by specialised photoreceptors, including phytochromes^50–53^, cryptochromes^49,54,55^, phototropins^56^ and UVR8, the UV-B receptor^23,24,26,57^. Signals from these photoreceptors converge on regulatory hubs such as the CONSTITUTIVE PHOTOMORPHOGENIC 1 (COP1)/SPA–HY5 module and PHYTOCHROME-INTERACTING FACTOR (PIF) transcription factors to direct photomorphogenesis^24,26,27,58–62^. UV-B occupies a dual position in this framework: at ambient levels it acts as a photomorphogenic cue that triggers protective acclimation, while at high doses it causes DNA damage and oxidative stress. Overall, our data captured dynamic photophysiological responses (Fig. 2a, b, c).

**Figure 2.**
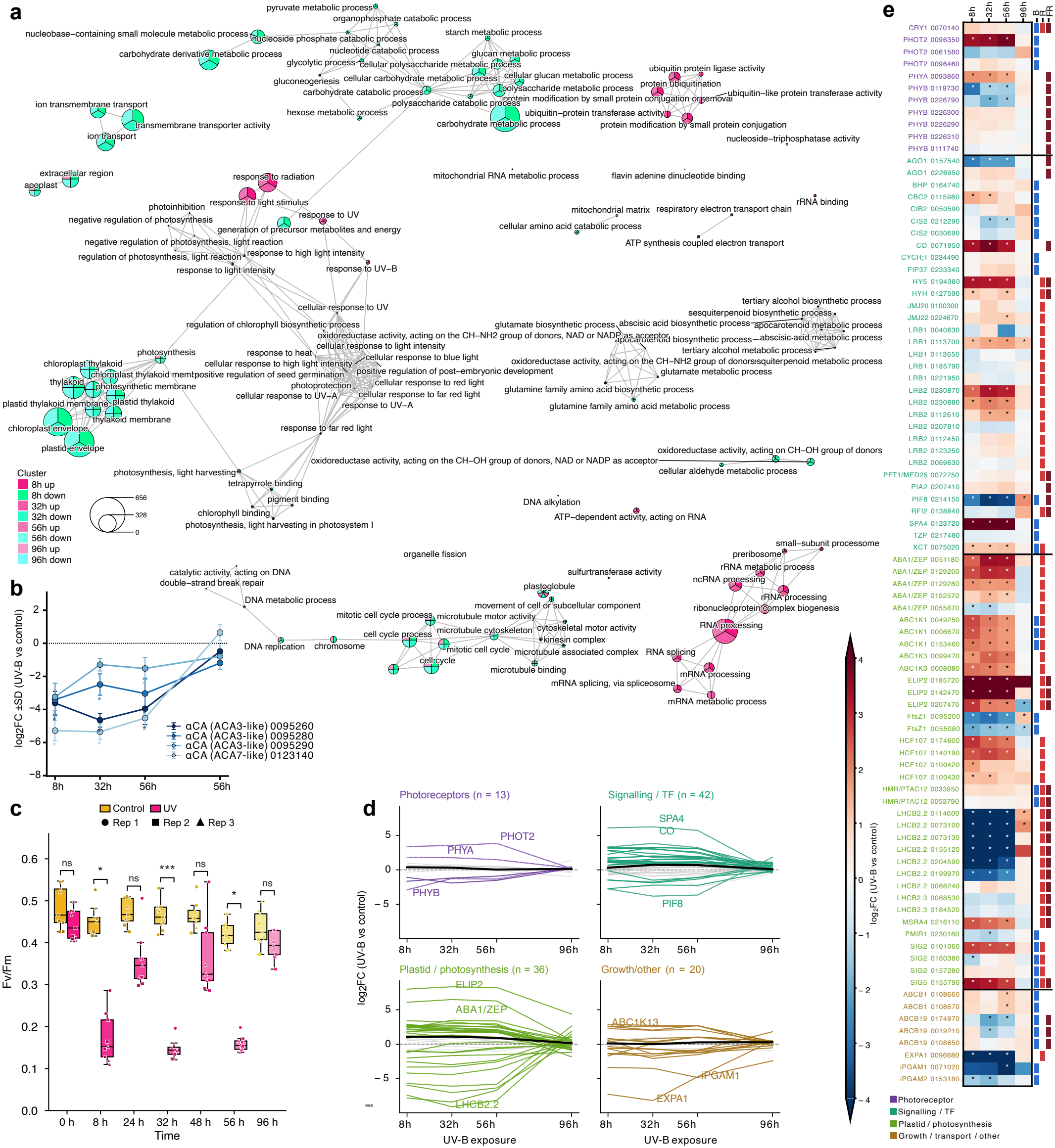
UV-B represses photosynthesis-related genes and PSII efficiency while inducing photoprotective and light-signalling genes. **(a)** Network of Gene Ontology (GO) terms enriched among up- and down-regulated genes at 8, 32, 56 and 96 h of the UV-B time course. Each node is an enriched term; node size scales with the number of genes, and pie segments show the contribution of each cluster (time point × direction; colour key at left). Edges connect terms that share genes. **(b)** Expression of α-carbonic anhydrase genes (three *ACA3*-like, one *ACA7*-like) shown as log₂FC (UV-B vs control) ± SD across the time course. Asterisks mark significant differential expression (adjusted *P* < 0.01). **(c)** Maximum quantum yield of PSII (Fᵥ/Fₘ) in control (yellow) and UV-B-treated (magenta) cultures from 0 to 96 h. Box plots show median and interquartile range, whiskers 1.5 × IQR; symbols denote three biological replicates and points individual measurements. Pale boxes (24 h and 48 h) were measured after the overnight dark period. ns, not significant; *P* < 0.05; *P* < 0.001; Welch’s and adjusted *P* values with Holm’s method. **(d)** Right, heat map of log₂FC (UV-B vs control) for selected genes grouped as photoreceptors (purple), signalling and transcription factors (teal), plastid and photosynthesis (light green) and growth and transport (brown). Gene names refer to the closest *Arabidopsis* homologue, followed by the *Mesotaenium* gene ID. Asterisks mark significant differential expression (adjusted *P* < 0.01). Coloured boxes on the right indicate annotation to responses to blue (B), red (R) and far-red (FR) light; annotations are based on Arabidopsis BBH. Left, the same genes plotted as log₂FC trajectories per category (photoreceptors, n = 13; signalling/TF, n = 42; plastid/photosynthesis, n = 36; growth/other, n = 20); the black line is the category median and selected genes are labelled.

Exposure of *Mesotaenium* to UV-B caused rapid photoinhibition followed by recovery (Fig. 2c). The maximum quantum efficiency of photosystem II (Fv/Fm) fell from ∼0.45 in controls to ∼0.15–0.18 at 8, 32 and 56 h. Values were intermediate at 24 and 48 h, after the overnight dark period, and were indistinguishable from controls by 96 h. The transcriptome mirrored this trajectory (Fig. 2a). Genes repressed between 8 and 56 h were enriched for photosynthesis, light harvesting and thylakoid membranes, for carbohydrate and starch metabolism and ion transport, and for cell-cycle functions including DNA replication, mitosis and microtubule-based movement. Induced genes were enriched for responses to UV, UV-B and light stimuli, for RNA processing and ribosome biogenesis, for protein ubiquitination, and for apocarotenoid and abscisic acid biosynthesis. Consistent with reduced carbon fixation, α-carbonic anhydrase genes were repressed 8- to 40-fold (log₂FC −3 to −5.4) and returned to near-control levels by 96 h (Fig. 2b).

To resolve how UV-B engages light perception, we traced *Mesotaenium* homologues of Arabidopsis genes annotated to responses to blue, red, far-red and UV-B light (Fig. 2d). Photoreceptor transcripts responded modestly and in different directions. *PHYA* (log₂FC +1.5 to +1.8) and one *PHOT2*-like gene (+3.4 to +3.8) were induced, two *PHYB*-like genes were repressed, and *CRY1* and *UVR8* were not induced. By contrast, downstream regulatory hubs responded strongly. *HY5* (+3.1 to +3.3) was induced together with *SPA4* (+5.7 to +6.2), the *COP1* partner, and three homologues of *DWD HYPERSENSITIVE TO UV-B 1* (*DHU1*; +1.9 to +3.2), a negative regulator of UV-B signalling. *CONSTANS* (+3.2 to +3.8) was also induced. Conversely, *PIF8* was repressed (−2.8 to −3.8) before switching to induction at 96 h (+1.8). Two *DDB2* homologues, which initiate repair of UV-induced DNA lesions, were among the most strongly induced genes (+4.0 to +4.6). This places a COP1/SPA–HY5-like module and DNA repair at the core of the response.

Plastid-associated genes showed the clearest signature of photoprotective acclimation. Homologues of the *EARLY LIGHT-INDUCED PROTEIN* (*ELIP*)*2* rose up to ∼250-fold (log₂FC +6 to +8). The stress-responsive plastid *SIGMA FACTOR* (*SIG*)*5* (+2.8 to +3.4) and the zeaxanthin epoxidase ABA1 were also induced. Meanwhile, Light-Harvesting Chlorophyll a/b-Binding Protein (LHCB)2 antenna genes (−3 to −9), plastid division (Filamenting temperature-sensitive mutant Z; FtsZ1) and the cell-wall expansin *EXPA1* (−7 to −8) were repressed. Strikingly, the response was largely reversible. The number of differentially expressed light-signalling genes fell from 76 at 8 h to 11 at 96 h. Of the genes that changed more than four-fold during exposure, 82% had returned to within two-fold of control levels, and LHCB2 transcripts recovered to or slightly above control levels. Together with the recovery of the Fv/Fm ratio, these data indicate that, at the dose applied, UV-B acts on *Mesotaenium* both as a stressor that transiently inhibits photosynthesis and as a signal that engages HY5-centred acclimation, DNA repair and photoprotection, from which the cells recover within two days.

### (Apo)carotenoid and ABA-related genes respond dynamically

Land plants use a multilayered molecular network to respond to environmental cues, with phytohormones as key modulators of this response^1,39,63–66^. Despite a long search for the deep evolutionary origin of phytohormones in streptophyte algae, the results were mixed^65–67^. Abscisic acid (ABA) illustrates this: homologues of its core signalling module (PYL receptors in Zygnematales and Serritaenials^10^, clade A PP2Cs, SnRK2s and ABF transcription factors) occur in zygnematophytes, yet they appear to act differently than in land plants. The PYL homologue of *Zygnema circumcarinatum* inhibits PP2Cs constitutively, without ABA^67,68^; ABA-dependent perception arose from such ligand-independent regulators only in land plants, where strict ABA dependency of the receptors was gained independently in mosses and in flowering plants^69^. In *Mesotaenium*, the transcription factor ABF is phosphorylated and central to the hyperosmotic stress response although ABA is not detectable, with calcium-dependent protein kinases (CDPKs) and histidine kinases implicated upstream^68^. The signals that act in streptophyte algal stress physiology remain largely obscure. We therefore screened which specialised metabolic routes that can give rise to signals (and to compounds with other functions) responded to UV-B.

UV-B exposure triggered a strong reprogramming of specialised metabolism that mirrored the reversible physiological behaviour (cf. Fig. 2c and Fig. 3a,b). Of 176 genes assigned to eight pathway classes, those associated with tetrapyrroles and chlorophyll responded most strongly (median maximal |log₂FC| = 3.0). This was driven by a coordinated repression of light-harvesting complex genes of up to ∼500-fold (log₂FC −7 to −9) between 8 and 56 h. Carotenoid and apocarotenoid genes, by contrast, were predominantly induced (72% of genes). Most prominently, two carotenoid cleavage dioxygenases (log₂FC +4.2 to +4.8) and the β*-CAROTENE ISOMERASE D27* (+3.4 to +4.2) were induced, whereas *LYCOPENE* ε*-CYCLASE* was repressed (−3.0 to −3.5). This pattern suggests a redirection of carotenoid flux away from lutein towards the β-branch and apocarotenoids. Five members of the sterol desaturase family were uniformly induced (+2.7 to +3.7), while chalcone synthase and a chalcone isomerase-like gene were repressed (−2.4 and −3.1); notably, *Mesotaenium* lacks most homologues of the flavonoid pathway (see below). Most responses resolved by 96 h: 69% of genes that changed more than four-fold between 8 and 56 h had returned to within two-fold of control levels.

**Figure 3.**
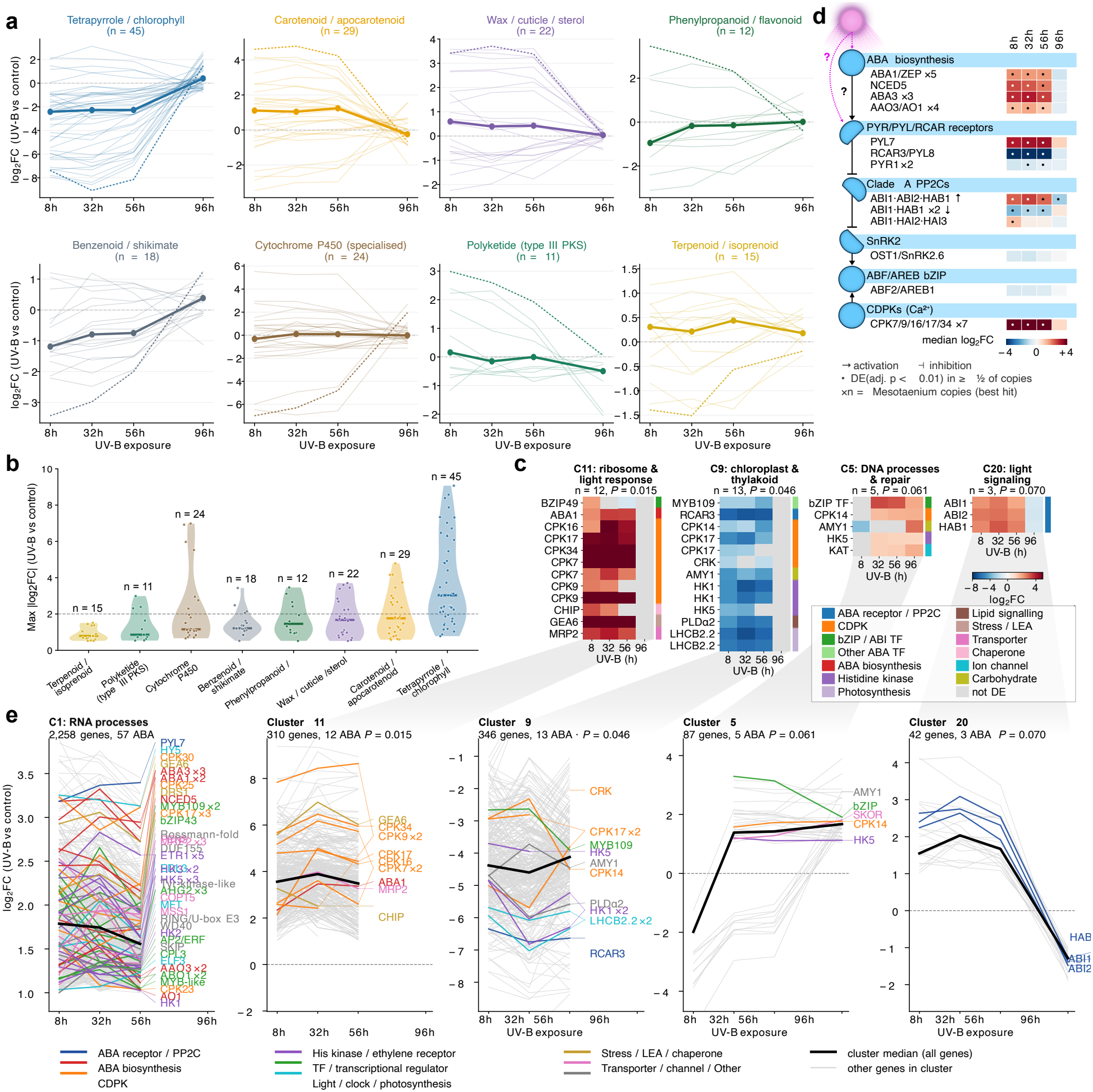
UV-B reprograms specialised metabolism and ABA signalling genes in *Mesotaenium*. **(a)** Expression trajectories (log₂FC, UV-B vs control) of genes in eight specialised-metabolism categories: tetrapyrrole/chlorophyll (n = 45), carotenoid/apocarotenoid (n = 29), wax/cuticle/sterol (n = 22), phenylpropanoid/flavonoid (n = 12), benzenoid/shikimate (n = 18), specialised cytochrome P450 (n = 24), type III polyketide synthase (n = 11) and terpenoid/isoprenoid (n = 15). Thin lines show individual genes, the bold line the category median and dotted lines the gene with the largest absolute change. **(b)** Maximum absolute log₂FC reached by each gene over the time course, per category. Violins show the distribution, points individual genes and horizontal bars the median; the dashed line marks |log₂FC| = 2. **(c)** Heat maps of abscisic acid (ABA)-associated genes in co-expression clusters significantly or marginally enriched for ABA-associated genes: C11 (ribosome and light response; n = 12, *P* = 0.015), C9 (chloroplast and thylakoid; n = 13, *P* = 0.046), C5 (DNA processes and repair; n = 5, *P* = 0.061) and C20 (light signalling; n = 3, *P* = 0.070). Cluster names reflect their dominant GO terms; *P* values are for ABA-gene enrichment (hypergeometric test). Colour bars at right give the functional class of each gene; grey cells are not differentially expressed. **(d)** Schematic of the ABA biosynthesis and signalling pathway with the median log₂FC of the *Mesotaenium* homologues of each component at 8, 32, 56 and 96 h. ×n gives the number of *Mesotaenium* copies (best hit); dots mark components for which at least half of the copies are differentially expressed (adjusted *P* < 0.01). Arrows indicate activation, bars inhibition; question marks denote hypothetical links between UV-B perception and ABA biosynthesis and perception. **(e)** Expression profiles of co-expression cluster C1 (RNA processes; 2,258 genes, 57 ABA-associated) and of clusters C11 (310 genes, 12 ABA-associated), C9 (346 genes, 13), C5 (87 genes, 5) and C20 (42 genes, 3) shown in (c). Grey lines are all genes in the cluster, the black line the cluster median, and coloured, labelled lines ABA-associated genes by functional class. Clusters were inferred with a Dirichlet process Gaussian mixture model.

To place these changes in a signalling context, we examined homologues of 685 ABA-associated Arabidopsis loci across UV-B co-expression clusters (Fig. 3c,e). ABA-related genes were over-represented in clusters 11 (*P* = 0.015) and 9 (*P* = 0.046), with weaker trends in clusters 5 and 20 (*P* = 0.061 and 0.070; hypergeometric test). Cluster 11, strongly induced from 8 to 56 h, was dominated by *CA²*⁺*-DEPENDENT PROTEIN KINASES* (*CPK7*, *CPK9*, *CPK16*, *CPK17* and *CPK34*), together with the zeaxanthin epoxidase ABA1, the LATE EMBRYOGENESIS ABUNDANT (LEA) protein GEA6 and the ABC transporter MRP2. Cluster 9 comprised repressed genes, including the ABA receptor RCAR3/PYL8 (log₂FC −6.3 to −6.8), histidine kinases and LHCB2.2. Cluster 20 contained the clade A PP2Cs, which were induced up to 56 h and repressed at 96 h. The largest cluster (cluster 1; 2,258 genes with sustained induction from 8 to 56 h) contained 57 ABA-related genes. These included the core biosynthetic genes ABA1, ABA3, NCED5 and AAO3, the receptor PYL7, the light-signalling hub HY5 and five ETR1-like ethylene receptors. CDPKs and ETR-related histidine kinases also feature prominently in the ABA-independent hyperosmotic stress response of *Mesotaenium*^68,70^, suggesting that UV-B engages kinase circuits shared with other abiotic stresses.

Mapped onto the canonical ABA module, these data indicate that UV-B induces homologues of ABA biosynthesis genes (Fig. 3d). Genes with best hits to 9*-CIS-EPOXYCAROTENOID DIOXYGENASE 5* (*NCED5*), *ABA DEFICIENT* (*ABA*)*3*, *ABA1* and *ABSCISIC ALDEHYDE OXIDASE 3* (*AAO3*) were up-regulated 2- to 9-fold between 8 and 56 h; as *Mesotaenium* lacks a bona fide NCED^68^, the *NCED5* best hit probably represents another carotenoid cleavage dioxygenase. This was accompanied by induction of *ABI1*, *ABI2* and *HAB1* (log₂FC +2.3 to +2.8), which in land plants are hallmark ABA-induced feedback regulators. Receptor genes diverged: PYL7 was induced (+3.2 to +3.4) and RCAR3/PYL8 strongly repressed.

These changes need not alter ABA sensitivity, because the zygnematophyte PYL homologue inhibits PP2Cs independently of ABA and ABA-dependent receptor activity was acquired only in land plants^68,69^ By contrast, the single-copy OST1-like SnRK2 and the ABF/AREB homologue did not change significantly, consistent with regulation of these components at the post-translational level; indeed, ABF is the most strongly phosphorylated transcription factor of *Mesotaenium* within one hour of hyperosmotic stress^68^. No *CYP707A* homologue was identified among best hits. In parallel, seven CDPK genes were strongly induced (median log₂FC +4.8), pointing to a Ca²⁺-dependent branch that could converge on ABA-responsive transcription, as proposed for a CDPK–ABF axis in *Mesotaenium*, in which CDPKs likely interact with ABF and putative ABF binding sites lie upstream of CDPK and LEA genes ^68^. Together, these data suggest that UV-B engages homologues of ABA biosynthesis and of its feedback circuitry in this zygnematophyte alga while transiently dismantling the light-harvesting machinery. Because ABA has not been detected in *Mesotaenium*, neither under temperature and light^71^ nor hyperosmotic stress^68^, these homologues may act independently of the hormone, as described for the CDPK–ABF axis. Direct measurement of ABA levels under UV-B will be needed to establish whether hormone accumulation underlies this response.

### Recurrent UV-B establishes a stable acclimated state

To test whether *M. endlicherianum* acclimates to recurrent UV-B, we monitored the cells exposed cultures to UV-B (1.5 W m⁻²) for 4 h per day for up to 14 days (Fig. 4a,b,c). The first 4-h exposure reproduced the acute response. Fv/Fm was reduced by 66% (0.14 ± 0.07 versus 0.41 ± 0.04 in controls; n = 3; *P* = 0.012), and 6,092 genes were differentially expressed (2,903 up, 3,189 down; Fig. 4d,e). In both conditions, Fv/Fm declined with culture age and the higher PAR. After 7 and 14 daily exposures, however, UV-B-treated cultures were only 23% and 30% below controls (0.22 ± 0.04 versus 0.28 ± 0.06, and 0.13 ± 0.02 versus 0.18 ± 0.06), and these differences were not significant (*P* = 0.21 and 0.27). UV-B-treated cells also showed no obvious morphological damage (Fig. 4b). The transcriptional response contracted but persisted: 4,061 genes were differentially expressed at 7 d and 3,204 at 14 d, and the number changing more than four-fold fell from 1,871 at 4 h to 690 at 14 d. The functional profile of the response was conserved across time points (Fig. 4f). Photosynthesis, thylakoid, plastid-envelope and carbohydrate-metabolism terms were enriched among repressed genes, whereas responses to light, radiation and UV were enriched among induced genes. Down-regulation of glycolysis and nucleotide metabolism, and up-regulation of protein ubiquitination, were largely confined to 4 h.

**Figure 4.**
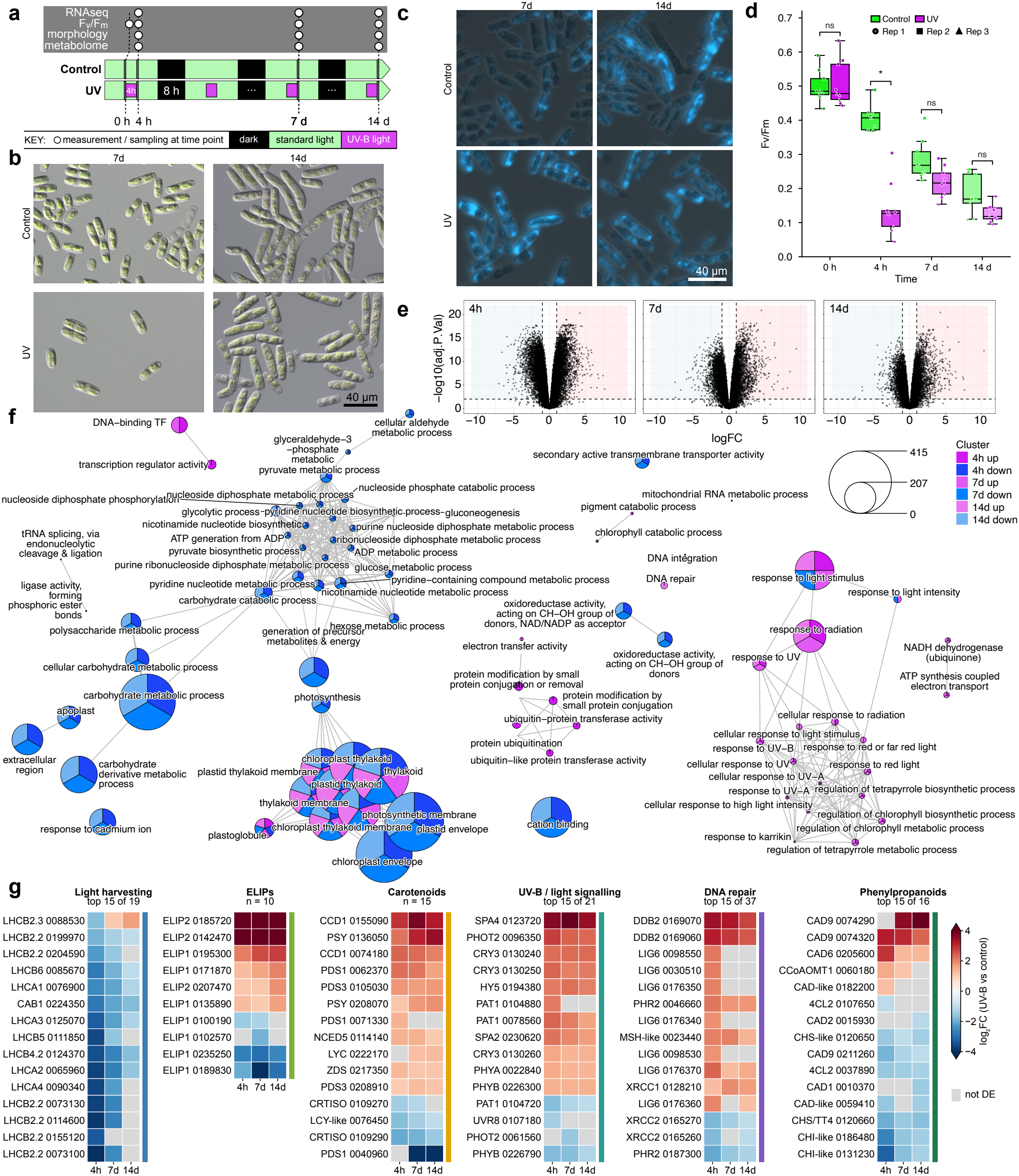
Repeated UV-B exposure over two weeks leads to a sustained but attenuated response in *Mesotaenium*. **(a)** Experimental design. Cultures received 1.5 W m⁻² UV-B (magenta) for 4 h daily for (i) 1 day, (ii) 7 days, and (iii) 14 days under a light–dark regime (standard light, green; dark, black) until 14 d; ellipses indicate repeated cycles (not to scale). Circles indicate sampling for RNA-seq, Fᵥ/Fₘ, morphology and metabolome at 0 h, 4 h, 7 d and 14 d; the reference point was taken 30 min before the first exposure. **(b)** Brightfield micrographs of control and UV-B-treated cells at 7 d and 14 d. Scale bar, 40 µm. **(c)** Autofluorescence micrographs of control and UV-B-treated cells at 7 d and 14 d. Scale bar, 40 µm. **(d)** Fᵥ/Fₘ of control (green) and UV-B-treated (purple) cultures at 0 h, 4 h, 7 d and 14 d. Box plots as in Fig. 2c; symbols denote three biological replicates. ns, not significant; \**P* < 0.05; Welch’s and adjusted *P* values with Holm’s method. **(e)** Volcano plots of UV-B vs control at 4 h, 7 d and 14 d; thresholds and shading as in Fig. 1g. **(f)** Network of GO terms enriched among up- and down-regulated genes at 4 h, 7 d and 14 d. Node size scales with the number of genes and pie segments show the contribution of each cluster (colour key at right); edges connect terms that share genes. **(g)** Heat maps of log₂FC (UV-B vs control) at 4 h, 7 d and 14 d for genes involved in light harvesting (top 15 of 19), *EARLY LIGHT-INDUCED PROTEINs* (*ELIP*s; n = 10), carotenoid metabolism (n = 15), UV-B and light signalling (top 15 of 21), DNA repair (top 15 of 37) and phenylpropanoid metabolism (top 15 of 16). Where more than 15 genes are present, the 15 with the largest absolute log₂FC are shown. Gene names refer to the closest Arabidopsis homologue, followed by the *Mesotaenium* gene ID; grey cells are not differentially expressed.

Daily exposure established a stable core response. Of the 3,204 genes differentially expressed at 14 d, 2,266 (71%) were already differentially expressed at 4 h. Of the genes differentially expressed at all three time points, 99% changed in the same direction throughout, and about 90% of all long-term differentially expressed genes (DEGs) had also responded in the time series. This core included the light-signalling components *SPA4* (log₂FC +3.5 to +4.0), HY5 (+2.0 to +2.2), *PHOT2* (+2.3 to +2.8) and two *CRY3* (cry-DASH) homologues (+2.0 to +2.3). As expected, DNA-repair genes such as *DDB2* (+2.5 to +3.4) and the photolyase *PHR2* (+1.8 to +2.1) responded, as did *CAROTENOID CLEAVAGE DIOXYGENASE 1* (*CCD1*; +2.0 to +3.8), in line with the time series. All of these had returned to baseline by 96 h in the time series (for example HY5 −0.4, SPA4 −0.1, DDB2 −0.3 and CCD1 −0.7). Some protective genes were even reinforced by repeated exposure. ELIP2 homologues rose from +4.5 at 4 h to +9.4 at 7 d and +10.4 at 14 d, and phytoene synthase from +2.2 to +3.5. Light-harvesting genes, in contrast, were repressed less strongly than in the time series (log₂FC about −4 at 4 h versus −7 to −9 at 8–56 h), and this repression eased progressively. LHCA2, for example, went from −3.7 at 4 h to −1.6 at 14 d, and LHCB2.3 switched to induction (+1.1 and +1.7 at 7 and 14 d). Together with the restoration of Fv/Fm, these data indicate a stable acclimated state in which photoprotection, HY5-centred light signalling and DNA repair stay engaged while the photosynthetic apparatus is rebuilt (Fig. 4g).

The long-term treatment also revealed responses that emerged only with time. A set of 524 genes was differentially expressed at 7 and 14 d but not at 4 h. *CINNAMYL ALCOHOL DEHYDROGENASE* (*CAD*) has emerged as recurrent highly stress-responsive gene in zygnematophytes^71,72^. The most prominent phenylpropanoid example was a *CAD* homologue (*CAD9*; Me1_v2_0074290). It was not differentially expressed at 4 h but reached +3.6 at 7 d and +4.9 at 14 d, mirroring its gradual rise during the time series (from +1.0 at 32 h to +3.6 at 96 h). A second CAD9 copy remained induced throughout (+2.3 to +3.2). By contrast, chalcone synthase and the chalcone isomerase-like homologues stayed repressed at all time points (−1.0 to −3.3) (Fig. 4g). In line with this, UV-B-treated cells showed increased autofluorescence in the UV range of coumarins (excitation at 385 nm) after 7 and 14 days, consistent with accumulation of phenolic compounds (Fig. 4c). Together, these results show that *M. endlicherianum* turns an acute, largely reversible UV-B stress response into a stable acclimated state. Photosynthetic efficiency is maintained in this state, protective and repair pathways remain active and partly reinforced, and phenylpropanoid gene expression shifts towards hydroxycinnamate- and monolignol-type steps rather than the canonical flavonoid entry points that dominate UV-B screening in land plants.

### UV-B reshapes phenolic metabolism with a divergent gene toolkit

To place the UV-B response of *Mesotaenium* in the context of land-plant specialised metabolism, we combined the time-resolved transcriptome with untargeted metabolomics on a single pathway map spanning the shikimate pathway, aromatic amino acid metabolism, the phenylpropanoid core, coumarins and flavonoids (Fig. 5a–d; Extended Data Figs. 2, 3; Table S1). The *Mesotaenium* genome encodes most of the shikimate pathway and the branches towards phenylalanine, tyrosine and tryptophan, but neither KEGG orthology assignments nor Arabidopsis best-hit searches identified homologues of *PHENYLALANINE AMMONIA-LYASE* (*PAL*), *TYROSINE AMMONIA-LYASE* (*TAL*), *CINNAMATE 4-HYDROXYLASE* (*C4H*) or p*-COUMAROYL-SHIKIMATE 3*′*-HYDROXYLASE* (C3′H), consistent with previous results^29^. Downstream of *CHALCONE SYNTHASE* (CHS), we found only FAP-type chalcone isomerase-like-coding genes and no homologues of *F3H*, *F3*′*H*, *FNS*, *FLS*, *DFR*, *ANS*, *LAR* or the coumarin-forming *F6*′*H*; consequently, the Arabidopsis flavone/flavonol and anthocyanin KEGG maps contain no *Mesotaenium* genes. Phylogenetic analyses support this picture: the *Mesotaenium* 4CL candidates fall into zygnematophyte clades rather than with Arabidopsis 4CL1/2/3/5, the five *Mesotaenium* cytochrome P450s recovered with C4H lie outside the CYP73 clade, and the CAD homologues group with sequences from streptophyte algae rather than with the angiosperm lignin CADs (Fig. 5e). The phenylpropanoid toolkit of this close algal relative of land plants is therefore not simply a reduced version of the embryophyte pathway, but consists of algal-specific lineages of the enzyme families from which the land-plant pathway was later built.

**Figure 5.**
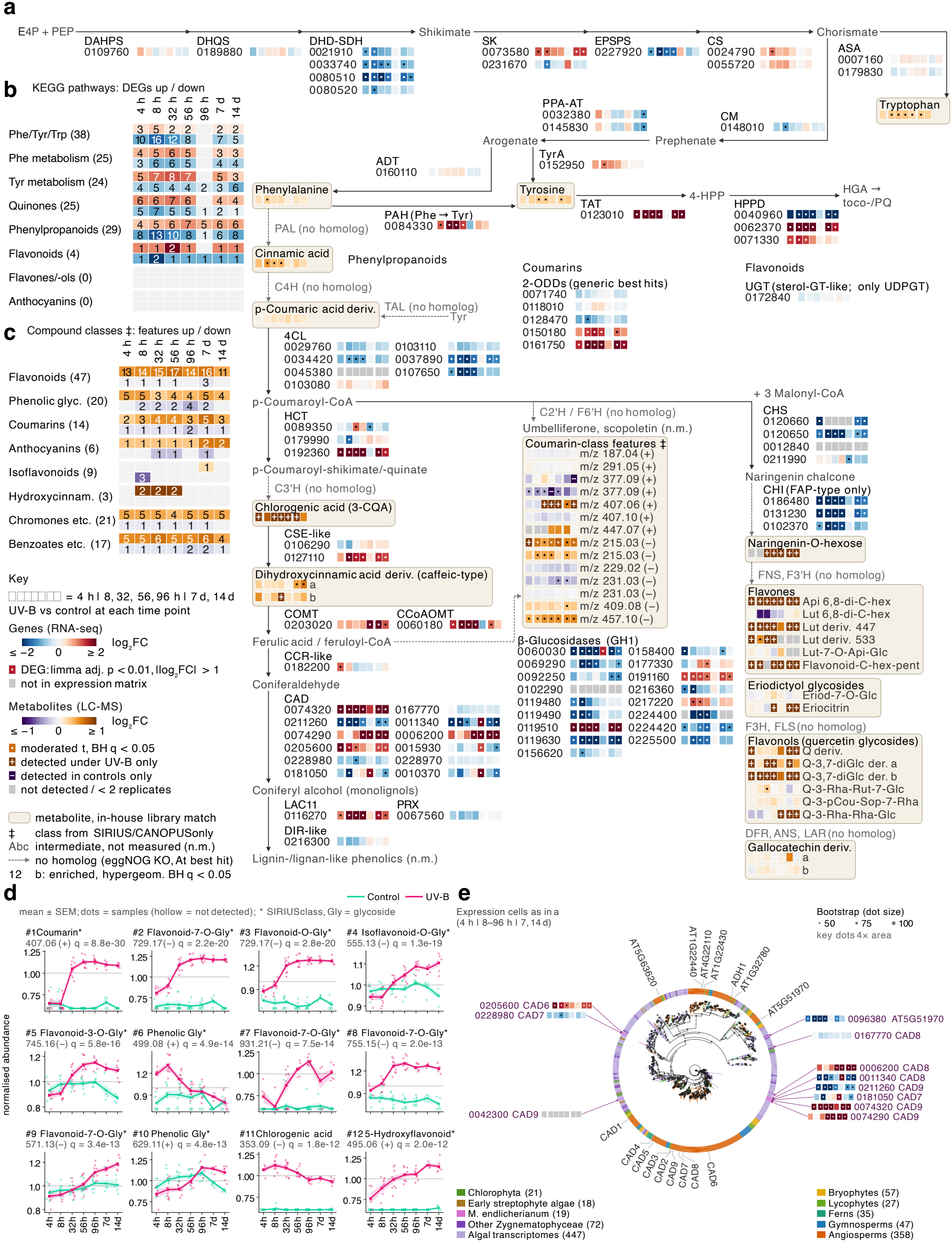
UV-B reprograms phenolic metabolism in *Mesotaenium* without a canonical flavonoid pathway. **(a)** Integrated map of the shikimate pathway, aromatic amino acid metabolism, the phenylpropanoid core, coumarins and flavonoids. *Mesotaenium* genes (Me1_v2 prefix omitted) were assigned to enzyme steps by eggNOG KEGG orthology and Arabidopsis best hits; dashed grey arrows mark steps for which no homologue was found, and italic labels denote intermediates that were not measured (n.m.). Each gene carries seven cells (4 h | 8, 32, 56, 96 h | 7 d, 14 d) showing the log₂ fold change of UV-B versus control, calculated from voom-transformed, qsmooth-normalised counts as the mean of paired UV-B − control differences (three biological replicates at 8–96 h; five sample pairs at 4 h, 7 d and 14 d), clipped at ±2; dots mark differentially expressed genes (limma adjusted *P* < 0.01 and |log₂FC| > 1), and grey cells mark genes absent from the expression matrix. Beige boxes are LC-MS features matched to the in-house library, and ‡ marks features assigned only to a SIRIUS/CANOPUS compound class. Metabolite cells show the log₂ fold change of UV-B versus control after normalisation to sample weight and feature mean, log₂ transformation and averaging of technical measurements within each of three biological replicates, clipped at ±1; dots mark *q* < 0.05 (moderated *t*-test with empirical-Bayes variance, Benjamini–Hochberg correction within each time point), ‘+’ marks features detected in at least two UV-B replicates and in no control, ‘–’ marks the reverse, and grey marks features not detected or detected in fewer than two replicates per group. **(b)** Numbers of up-regulated (upper half of each cell, red) and down-regulated (lower half, blue) genes per time point in selected Arabidopsis KEGG pathways; numbers in parentheses give the *Mesotaenium* genes assigned to each pathway via eggNOG map identifiers, shading is proportional to the fraction of pathway genes that changed, and bold numbers indicate hypergeometric enrichment (Benjamini–Hochberg *q* < 0.05 across 134 pathways; universe of 3,408 expressed genes with an Arabidopsis KEGG map). **(c)** Numbers of features increased (orange) or decreased (purple) per time point in phenylpropanoid-related SIRIUS/CANOPUS compound classes, counting features with *q* < 0.05 or detected in only one condition; numbers in parentheses give the features per class. **(d)** The twelve most temporally dynamic phenylpropanoid-related features, ranked by an *F*-test of the time and UV × time terms (abundance ∼ level + treatment × time; Benjamini–Hochberg *q*). Lines show mean ± s.e.m. of normalised abundance with levels I–III pooled, dots show individual samples, and hollow dots show samples in which the feature was not detected, plotted at 97% of the feature minimum; sampling times are evenly spaced and not to scale. Panel titles give *m/z* and ionisation mode; bold titles are in-house library matches, asterisks denote SIRIUS compound classes, and Gly denotes glycoside. **(e)** Maximum-likelihood phylogeny (IQ-TREE) of 1,101 CINNAMYL ALCOHOL DEHYDROGENASE (CAD) homologues retrieved with Arabidopsis AT3G19450 (CAD4) as query, shown as a circular phylogram with branch lengths to scale; dot size at internal nodes scales with UFBOOT support, branches and the outer ring are coloured by lineage, Arabidopsis sequences are labelled by gene name or AGI code, and *Mesotaenium* tips carry the expression cells described in **(a)**, labelled with gene ID and Arabidopsis best hit. 2-ODD, 2-OXOGLUTARATE-DEPENDENT DIOXYGENASE; 3-CQA, 3-CAFFEOYLQUINIC ACID; 4CL, 4-COUMARATE:CoA LIGASE; 4-HPP, 4-hydroxyphenylpyruvate; ADT, AROGENATE DEHYDRATASE; ANS, ANTHOCYANIDIN SYNTHASE; ASA, ANTHRANILATE SYNTHASE α; C2′H, *p*-COUMAROYL-CoA 2′-HYDROXYLASE; C3′H, *p*-COUMAROYL SHIKIMATE 3′-HYDROXYLASE; C4H, CINNAMATE 4-HYDROXYLASE; CCoAOMT, CAFFEOYL-COA *O*-METHYLTRANSFERASE; CCR, CINNAMOYL-CoA REDUCTASE; CHI, CHALCONE ISOMERASE; CHS, chalcone synthase; CM, chorismate mutase; COMT, caffeic acid *O*-methyltransferase; CS, chorismate synthase; CSE, caffeoyl shikimate esterase; DAHPS, 3-DEOXY-D-ARABINO-HEPTULOSONATE 7-PHOSPHATE SYNTHASE; DFR, dihydroflavonol 4-reductase; DHD-SDH, dehydroquinate dehydratase–shikimate dehydrogenase; DHQS, 3-dehydroquinate synthase; DIR, dirigent protein; E4P, erythrose 4-phosphate; EPSPS, 5-enolpyruvylshikimate-3-phosphate synthase; F3H, flavanone 3-hydroxylase; F3′H, flavonoid 3′-hydroxylase; F6′H, feruloyl-CoA 6′-hydroxylase; FAP, fatty-acid-binding protein; FLS, flavonol synthase; FNS, flavone synthase; GH1, glycoside hydrolase family 1; HCT, hydroxycinnamoyl-CoA:shikimate hydroxycinnamoyl transferase; HGA, homogentisate; HPPD, 4-hydroxyphenylpyruvate dioxygenase; LAC, laccase; LAR, leucoanthocyanidin reductase; PAH, phenylalanine hydroxylase; PAL, phenylalanine ammonia-lyase; PEP, phosphoenolpyruvate; PPA-AT, prephenate aminotransferase; PRX, peroxidase; SK, shikimate kinase; TAL, tyrosine ammonia-lyase; TAT, tyrosine aminotransferase; toco-/PQ, tocochromanols/plastoquinone; TyrA, arogenate dehydrogenase; UGT, UDP-glycosyltransferase.

Against this background, the transcriptional response was strongly structured. The most pronounced and persistent induction ran through the tyrosine branch: transcripts of phenylalanine hydroxylase (PAH; +1.2 to +2.2 log₂FC), tyrosine aminotransferase (TAT; +3.8 to +4.3) and one 4-hydroxyphenylpyruvate dioxygenase (HPPD; +2.2 to +3.3) increased from 4 to 56 h, whereas a second HPPD paralogue was almost completely silenced (Fig. 5a). Within the phenylpropanoid core, HCT (+2.3 to +3.5), COMT, CCoAOMT and LAC11 were induced, while CHS and the FAP-type CHI-like genes were repressed at nearly every time point. The CAD family showed the most heterogeneous response: 10 of its 12 members were differentially expressed, with paralogues induced or repressed at different times, and the six CAD-like genes that group together in the phylogeny responded in opposite directions. Strikingly, almost no gene on the map changed at 96 h, and phenylpropanoid biosynthesis was enriched among down-regulated genes only at 14 d, indicating that the transcriptional reprogramming is concentrated in an early pulse during the first days of irradiation.

The metabolome, in contrast, showed a sustained response that continued to build up after the transcriptional pulse. Between 95 and 454 features changed significantly at each time point (BH-adjusted *q* < 0.05), and 128–227 features per time point were detected exclusively in UV-B-treated cultures. Phenylalanine, tyrosine and particularly tryptophan increased modestly but repeatedly (up to 0.35 log₂FC), and cinnamic acid rose between 8 and 56 h, although its co-elution with phenylalanine leaves open whether it is partly an in-source fragment. Phenylpropanoid-related compounds behaved most clearly as UV-B-dependent metabolites: chlorogenic acid, apigenin 6,8-di-*C*-hexoside, naringenin-*O*-hexose and quercetin-3,7-di-*O*-glucoside derivatives were detected only in irradiated samples across most of the time series (Fig. 5a), and 13–17 of the 47 features assigned to flavonoid classes increased at every time point while at most three decreased (Fig. 5c). The most dynamic features overall were dominated by flavonoid glycosides, together with a coumarin-class feature and chlorogenic acid, which rose from 32 h onwards and remained elevated until 14 d (Fig. 5d). The early transcriptional response is thus translated into a lasting accumulation of UV-absorbing phenolic glycosides.

*Mesotaenium* thus mounts a coordinated, phenolic-centred UV-B response without the enzyme repertoire that defines the land-plant pathway of phenylpropanoid-derived compounds. Two features stand out: First, the strongest induction runs through tyrosine metabolism (PAH, TAT, HPPD) rather than through PAL and C4H, suggesting that phenolic metabolism in this alga draws on a different entry route and is closely linked to tyrosine-derived antioxidants such as tocochromanols and plastoquinone. Second, the core reactions that are present (4CL, HCT, *O*-methyltransferases and CAD) are encoded by algal-specific lineages rather than by the orthologues that later diversified in embryophytes, consistent with the view that the phenylpropanoid pathway emerged through radiations and divergences of pre-existing enzyme families^29^. The mismatch between the flavonoid-like metabolites detected and the missing canonical flavonoid enzymes may reflect non-canonical or promiscuous enzymes, a distinct biosynthetic logic, or the limits of class-level and library-based annotation; resolving it will require MS/MS-confirmed structures and functional characterisation of candidate enzymes, including the induced 2-oxoglutarate-dependent dioxygenases and the divergent CAD paralogues. Either way, our results place the capacity to build a UV-B-inducible phenolic shield in the algal ancestors of land plants and suggest that the canonical flavonoid pathway was assembled later, on top of this older regulatory and metabolic scaffold.

### Conclusion: a conserved logic of the UV response

Our time-resolved data reveal that the unicellular zygnematophyte *M. endlicherianum* responds to UV-B through a programme whose regulatory architecture closely parallels that of land plants. Within hours of exposure, UV-B induced photoinhibition and extensive transcriptional reprogramming, suppressing light harvesting, carbon fixation and cell division while activating a coordinated protective response. This encompassed a COP1/SPA–HY5-like signalling module, DNA repair mediated by DDB2 and photolyase, ELIP-dependent photoprotection, and a redirection of carotenoid metabolism towards the β-branch and apocarotenoid production. UV-B also activated ABA biosynthesis and its PP2C-mediated feedback circuitry, accompanied by strong induction of CDPKs.

The temporal dynamics of this response revealed a clear regulatory logic. Following UV-B withdrawal, the programme reversed within days, allowing photosynthetic efficiency to recover. Upon repeated exposure, however, damage-associated changes subsided while signalling, repair and photoprotection were maintained or reinforced, establishing a stable acclimated state. This distinction between a transient damage response and a persistent acclimation core closely parallels the separation of UV-B stress and UVR8-mediated acclimation in land plants. Thus, the conservation extends beyond the underlying gene repertoire to the temporal organization and regulatory logic of UV-B acclimation, suggesting that these features were established before plant terrestrialization.

At the same time, *M. endlicherianum* departs from the land-plant blueprint in instructive ways. UVR8 transcript abundance barely changed, consistent with land plants, in which UVR8 is regulated predominantly at the protein level. More strikingly, chalcone synthase and the chalcone isomerase-like genes were repressed rather than induced, and most canonical flavonoid enzymes are absent. Nevertheless, phenolic glycosides with flavonoid- and hydroxycinnamate-like signatures accumulated over two weeks, together with phenolic autofluorescence. These findings suggest that the upstream architecture of UV-B acclimation, encompassing perception, HY5-centred signalling, DNA repair and photoprotection, is deeply conserved across streptophytes, whereas the chemistry of UV-screening compounds may have diversified subsequently, with flavonoid-based screening becoming particularly prominent in land plants. Collectively, our findings suggest that a temporally structured UV-B acclimation programme predates plant terrestrialization, integrating rapid protection, reversible stress responses and durable acclimation. This regulatory toolkit may have provided an important foundation for the transition of streptophytes from aquatic environments to land.

## METHODS

### Phylogenetic analysis

To understand the evolutionary history of UVR8, SPA, PDX, HYH, CPK, PHOT, and homologs of the phenylproapanoid pathway, we used manually selected homologs as queries in a BLASTp search against a protein database inferred from the genomes of: *Arabidopsis thaliana* (Lamesch et al.^73^), *Arabidopsis lyrata* (V2.1;^74,75^), *Arachis hypogaea*^76^, *Brassica oleracea*^77^, *Brassica rapa*^78^ (FPsc v1.3), *Capsella grandiflora*^79^, *Triticum aestivum*^80^, *Carica papaya*^81^, *Oryza sativa*^82^ (v7), *Brachypodium distachyon*^83^ (v3.2), *Amborella trichopoda*^84^, *Gossypium hirsutum*^85^, *Theobroma cacao*^86^, *Solanum lycopersicum*^87^, *Nicotiana tabacum*^88^*, Zea mays*^89^ (V4), *Gnetum montanum*^90^, *Glycine max*^91^, *Picea abies*^92^, *Azolla filiculoides*^93^, *Isoetes taiwaniensis*^94^, *Sela*ginella moellendorffi*i*^95^, *Physcomitrium patens*^96^, *Sphagnum fallax*^97^, *Marchantia polymorpha*^98^, *Anthoceros punctatus*^99^, *Anthoceros agrestis*^99^, leveraging the diverse streptophyte algal genomes^19^, including *Mesotaenium endlicherianum*^14^ (building on the v2 gene models^21^), *Penium margaritaceum*^15^, *Spirogloea muscicola*^14^, *Chara braunii*^13^, *Klebsormidium nitens*^12^ (v1.1), *Chlorokybus melkonianii*^100^ — for naming, see Irisarri et al.^101^, *Mesostigma viride*^100^, *Zygnema circumcarinatum* SAG 698-1b, UTEX 1559 and UTEX 1560 as well as *Zygnema cylindricum* SAG 698-1a genome^16^, *Spirogyra pratensis*^20^ (strain MZCH10213), *Micromonas pusilla*^102^ (v3.0), *Ostreococcus lucimarinus*^103^ (v2.0), *Ulva mutabilis*^104^, *Chlamydomonas reinhardtii*^105^ (v5.6), and *Chlorella variabilis* (Blanc et al.^106^). All significant hits (*e* value cutoff of 10^-5^) were aligned with MAFFT^107^ (v7.490; L-INS-i). We computed maximum likelihood trees using IQ-TREE multicore version 2.0.7 for Linux 64-bit^108^ with 1000 ultrafast bootstrap pseudo-replicates^109^. The best models for protein evolution were determined by ModelFinder^110^ and the best model according to Bayesian Information Criterion was used.

### Algal strains

*Mesotaenium endlicherianum* SAG 12.97 was obtained from the Department Experimental Phycology and Culture Collection of Algae at Göttingen University (EPSAG)^111^.

### Cultivation of Algae on Solid Medium

For stock culturing, *M. endlicherianum* was stored on solid Bold’s Basal Medium (BBM) with vitamins and triple nitrate (3NBBM+ V) according to the recipe of Schlösser et al.^112^ (see also Bischoff and Bold ^113^ and Starr and Zeikus ^114^) at 15 °C under full-spectrum fluorescent lamps (5-10 μmol photons m^-2^ s^-1^; constant light). Stock cultures were used for the inoculation of experimental plates.

For easier sampling and reduction of agar and media contamination in metabolite samples, the agar was covered with cellophane (folia®, Max Bringmann KG). The cellophane was cut to petri dish size, autoclaved and applied using a heated Drigalsky spatula and five drops of sterile ddH_2_O. The biomass of one stock plate was diluted in 10 mL liquid medium at room temperature and 300 μL of the solution was spread on each plate using a sterile cooled Drigalsky spatula. Plating occurred under the sterile bench with sterile technique. The plates were closed using 3M Medical Micropore Tape, as it was shown to ensure better CO_2_ exchange than parafilm^115^.

For the UV-B exposure experiments, the plates were grown at 25–50 μmol photons m^-2^ s^-1^ (True Daylight PLUS, polyklima Climatic Grow Systems, 415–760 nm spectrum; Supplementary Fig. S1) for eight days with a 16/8 h light/dark cycle, before being transferred to the UV setup.

### Experimental Set-Up

The UV setup used the same grow lights in addition to a second channel for UV-B LEDs used in conjunction (UV-B 310 nm, polyklima Climatic Grow Systems, 281– 352 nm spectrum with a peak at 311 nm; Supplementary Fig. S1). They produced a UV-B intensity ranging from 1.53-1.62 W m^−2^ for the 14 d experiment and 1.3-1.41 W m^−2^ for the 5 d experiment, depending on location of the individual petri dish. The photosynthetically active radiation (PAR) values were 90 ± 10 μmol photons m^-2^ s^-1^. While PAR was applied with the previous 16/8 h light/dark cycle, for UV-treated samples UV was applied for 4 h (14 d experiment) and 8 h for the first three days (5 d experiment; Figs. 1d and 4a). To reduce condensation on the lids of the petri dishes, fans were installed to create air circulation.

On the day before the experiment started, the lids of plates dedicated for UV-B treatment were exchanged in the sterile bench with sterile technique. The new lids were quartz lids permeable to UV-B irradiation. The plates were closed again with micropore tape. The measurements of maximum quantum efficiency of photosystem II (Fv/Fm) were taken at three independent locations on a separate plate that was dark adapted for 10 min for each timepoint. Morphology assessment through microscopy was performed at each sampling timepoint using the Zeiss Axioscope 7 light microscope (Carl Zeiss AG, Germany) with DIC equipped with Zeiss Axiocam 208 color camera and ZEISS ZEN (blue edition) microscope camera software (Zeiss, Jena, Germany). Additionally, at each timepoint fluorescence microscopy images were taken using the Zeiss Axiovert 5 with the Zeiss Axiocam 305 mono camera and ZEISS ZEN (blue edition) microscope camera software (Zeiss, Jena, Germany). Autofluorescence was imaged with excitation at 385 nm (Colibri LED; exposure time 1,000 ms) and brightfield images with the TL lamp and auto-exposure. Sampling was performed as follows: three plates at each time point of the experiment were taken out of both settings, *Mesotaenium* was scraped off the cellophane and ½ of one plate taken for transcriptomics and the rest taken for metabolite analysis. Samples were frozen immediately using liquid N_2_ and stored at -70 °C, to stop any (non-) enzymatic reaction which would distort the results. The experiments were repeated three times to obtain biological triplicates.

### RNA isolation and sequencing

The Sigma Aldrich Spectrum™ Plant Total RNA-Kit was used for RNA extraction, following the “Spectrum Plant total RNA Isolation protocol A” protocol with the following modifications. The samples were already frozen in Biomasher II 1.5 ml microtubes. 500 µL of the prepared lysis solution/2-mercaptoethanol mixture was added to the sample. Biomasher II pestles attached to PowerMasher II (Funakoshi, Japan) were used to grind the biomass with the buffer, 10 times going up and down to ensure proper sample mixture at the bottom abrasive surface. The sample was frozen in liquid N_2_ and the grinding process repeated two more times. This was immediately vortexed and samples placed in an ultrasonic bath (DK Sonic DK-300H, 40 kHz, 120 W) for 5 min with constant ultrasonication. After incubation at 56 °C for 3 min, the solution was centrifuged for 1 min at 16,000 × g to remove cell debris. The supernatant was loaded onto the filtration columns. To bind RNA, protocol A with increased amount of Binding Solution of 750 µL was used and subsequently, the manufacturer’s protocol was followed. The sample was treated with DNAse I according to manufacturer’s protocol (Thermo Fisher). RNA concentration and quality was assessed using a NanoDrop Spectrophotometer ND-1000 and 1% agarose gel. 1 µL 6 x loading dye was added to 4 µL sample and incubated at 60 °C and on ice for 5 min each before loading onto the gel. The total RNA samples used for transcriptome analyses were again quantified, this time using a Qubit RNA HS Assay (Thermo Fisher Scientific, MA, USA). Quality was assessed by capillary electrophoresis using the Fragment Analyzer and the ‘Total RNA Standard Sensitivity Assay’ (Agilent Technologies, Inc. Santa Clara, CA, USA). Library preparation was performed using the ‘Illumina stranded mRNA Prep, Ligation‘ kit following the manufacturer’s instructions (Illumina Inc. San Diego, CA, USA). Briefly, to enrich the mRNAs from total RNA, a poly(A) capture was used, followed by fragmentation, the reverse synthesis of cDNA, adapter ligation, and library amplification. Bead purified libraries were normalized and finally sequenced on the NovaSeqX Plus platform (Illumina Inc. San Diego, CA, USA) set to 2×151 bp. The bclconvert tool (version 4.3.6) was used to convert the bcl files to fastq files as well for adapter trimming (Read 1 and Read 2 adapter trimming: ACTGTCTCTTATACACATCT) and demultiplexing. For the 5 d experiments, we obtained a total of 1,467,607,871 paired-end reads across the 24 samples (443.2 Gbp of data). For the 14 d experiments, we sequenced biological triplicates with two of them additionally as technical duplicates and obtained a total of 1,844,182,929 paired-end reads across the 30 samples (556.9 Gbp of data).

### Transcriptome analysis

The quality of the raw and processed reads was checked using FastQC (version 0.12.1) ^116^ and MultiQC (version 1.16) ^117^. Trimmomatic (version 0.39) ^118^ was used to process raw reads with the setting “ILLUMINACLIP:adapters/adapter.fasta:2:30:10:2:True LEADING:26 TRAILING:26 SLIDINGWINDOW:4:20 MINLEN:36”. The processed reads were pseudoaligned to cDNA of *M. endlicherianum* SAG 12.97 gene model V2 ^21^ with Kallisto (version 0.48.0) ^119^ with 100 bootstraps; the pseudoalignment rate was 92.4 ± 1.4 % for 5 d and 91.5 ± 1.5 % for 14 d. The samples were sequenced with the rf-stranded technique. Subsequent analysis was performed using R version 4.6.1. The transcript-level estimates were imported via the TxImport package (v. 1.40.0) ^120^ and estimated counts calculated based on abundance with “lengthScaledTPM”. edgeR (v. 4.10.5) ^121^ was used to filter (omitted genes with less than 1 count per million in at least 3 samples) and normalise (qsmooth and upperquartile method^122^) the counts. The data was subsequently transformed to log2-count per million via the voom function in the limma package (v3.68.5) ^123,124^. The principal component analysis was performed with stats (v. 4.6.1) and visualised with ggplot2 (v. 4.0.3)^125^. Functional annotations (eggNOG-mapper) were retrieved from Dadras et al.^21^. Gene ontology (GO) over-representation analysis (ORA) was performed using the clusterProfiler enricher function (v. 4.20.0)^126^ using a q-value and adjusted p-value cutoff of 0.05 each. The p-values were calculated using the Student test (Student^127^) and adjusted with the Benjamini and Hochberg (BH; Benjamini & Hochberg^128^) method. Over-representation of genes in each co-expression cluster was assessed with a one-sided hypergeometric test (equivalent to a one-sided Fisher’s exact test). For example, for ABA-associated genes the background comprised all clustered genes with an *Arabidopsis* best hit (N = 4,569), of which 184 had a best hit among 685 ABA-associated *Arabidopsis* loci. For a cluster of *n* genes containing *k* ABA-associated genes, *P* = Pr(X ≥ *k*), X ∼ Hypergeometric(N, 184, *n*).

### Temporal co-expression clustering

To identify groups of genes with similar temporal responses to UV, we clustered all genes that were differentially expressed (limma adjusted *P* < 0.01 and |log₂FC| > 1; see above) at a minimum of two of the four time points of the 5-day time series (8, 32, 56 and 96 h; *n* = 7,341 genes). Each gene was represented by its limma log₂ fold changes (UV versus control) at the four time points; time points at which a gene was not differentially expressed were set to zero, so that the profiles encode the timing and direction of significant responses. Each time point was then standardised to zero mean and unit variance across genes (StandardScaler, scikit-learn). Profiles were clustered with a Dirichlet process Gaussian mixture model (DPGMM)^129^ fitted by variational inference (BayesianGaussianMixture, scikit-learn^130^), using full covariance matrices, a truncation level of 30 components, a Dirichlet-process weight-concentration prior of 1/30, a maximum of 500 iterations, three initialisations and a fixed random seed (42). Because the Dirichlet process prior allows the data to determine how many components are occupied, the number of clusters was not set in advance. Each gene was assigned to the component with the highest posterior probability, and components containing more than 30 genes were retained and numbered consecutively. This yielded 23 co-expression clusters comprising 7,327 genes; the 14 genes in smaller components were left unassigned. Cluster profiles (Fig. 3e) show the log₂ fold changes of the member genes together with the cluster median at each time point. Clustering was performed in Python 3 with pandas, NumPy and scikit-learn.

### Pathway mapping and enrichment

Genes were assigned to KEGG pathway^131^ using the KEGG pathway (map) identifiers of the eggNOG-mapper annotation of the *M. endlicherianum* proteome^21^. To relate the data to land-plant metabolism, we restricted the analysis to the 134 pathways defined for *Arabidopsis thaliana* in KEGG (organism code ath) and to genes present in the expression data; the resulting background comprised 3,408 genes with at least one such pathway assignment. Enzyme steps on the pathway map (Fig. 5a) were assigned by KEGG orthology (KO) identifiers and Arabidopsis best hits, and steps for which neither approach identified a homologue are shown as missing. For each time point, differentially expressed genes (limma adjusted *P* < 0.01 and |log₂FC| > 1) were split into up- and down-regulated sets, and enrichment of each set in each pathway was tested with a one-sided hypergeometric test (scipy^132^), with the background described above. *P* values were adjusted for multiple testing across the 134 pathways separately for each time point and direction (Benjamini–Hochberg^128^), and pathways with *q* < 0.05 were considered enriched (bold in Fig. 5b).

### Metabolite extraction

Metabolites were extracted using a biphasic methanol-chloroform-water procedure adapted from Bligh and Dryer^133^ and optimized for plant tissues according to Weckwerth et al.^134^. Briefly, 10 mg of lyophilized *M. endlicherianum* material was used for each extraction. Three biological and five technical replicates were prepared. The plant material was homogenized for 1 min at 13 Hz following the addition of 700 µL of 100% methanol containing 0.4 µg/mL isovitexin (apigenin-6-C-glucoside, ≥99% purity) as an internal standard. Samples were subsequently shaken for 10 min at 4 °C and sonicated in a water bath for 5 min. After homogenization, 500 µL of 100% chloroform was added, followed by 700 µL of ddH_2_O to induce phase separation. The samples were vortexed and centrifuged at 10,000 x g for 5 min. Subsequently, 400 µL of the semi-polar (methanol-water) phase was collected and dried using a vacuum concentrator. For ultra-high-pressure liquid chromatography heated electrospray ionization mass spectrometry (UHPLC-HESI-MS) analysis, the dried extracts were reconstituted in 200 µL of 50% methanol, vortexed and sonicated for 5 min. Following centrifugation at 10,000 x g for 5 min at room temperature, 100 µL of the resulting supernatant was transferred for injection.

### UHPLC-ESI-MS analysis and data processing

Semi-polar metabolites were analyzed using an UPLC-HESI-MS, following previously established protocols^135,136^ (Alseekh et al., 2015; von Steimker et al., 2026). Chromatographic separation was performed using a reversed-phase HSS T3 C18 column (100 × 2.1 mm, 1.8 µm particle size; Waters UHPLC I-class), maintained at 40 °C. The mobile phases consisted of water containing 0.1% formic acid (solvent A) and acetonitrile containing 0.1% formic acid (solvent B). The flow rate was set to 400 µL/min, and 3 µL of each sample was injected. The UHPLC system was coupled to an Exactive Orbitrap Focus mass spectrometer (Thermo Fisher Scientific) equipped with a HESI source. Mass spectra were acquired in full-scan mode using both positive and negative ionization, covering an m/z range of 100-1,500. The resolution was set to 70,000 as established^137,138^ (Perez de Souza et al., 2019, Bulut et al. 2021). Mass spectra were acquired throughout the 0-19 min UHPLC gradient. Additionally, pooled samples were subjected to MS/MS analysis to support metabolite annotation.

Raw chromatograms were processed using RefinerMS (version 5.3; GeneData), including peak detection, alignment and integration. For subsequent analysis and annotation, only mass features eluting between 1 and 13 min, with intensities above 10,000, a signal-to-blank ratio exceeding 10%, and fewer than 80% missing values were retained. Metabolite annotation was performed based on previously established libraries described by von Steimker et al.^139^ and von Steimker et al.^136^ for negative and positive ionization modes, respectively. In addition, automated annotation was performed using SIRIUS^140^. Major chromatographic peaks were also manually inspected to ensure broad metabolite coverage. Data normalization was performed using sample weight and feature mean normalization (y = (x - mean) / (max - min).

### Genome-based re-quantification and reversibility analysis (Extended Data Fig. 1)

To verify the reversibility patterns using an independent workflow, reads were also processed with nf-core/rnaseq v3.14. using --aligner star_salmon, --skip_stringtie, --skip_biotype_qc, and automatic strandedness inference. Reads were trimmed with Trim Galore v0.6.7 (cutadapt v3.4), aligned in two-pass mode with STAR v2.7. against the *M. endlicherianum* V2 genome assembly (13,942 contigs) and quantified with Salmon v1.10.1. Gene-level abundances were imported with tximport (lengthScaledTPM), summing the 12 second RNA extractions of the 14-day experiment with their corresponding first extractions (edgeR::sumTechReps; pairwise log-CPM *r* = 0.968–0.995). Genes with CPM > 1 in at least three samples were retained, normalised with TMM, and modelled with limma-voom with per-experiment quality weights (voomWithQualityWeights, var.group = experiment. For Extended Data Fig. 1, differential expression was called at Benjamini–Hochberg adjusted *P* < 0.01 and |log₂FC| > 1 per contrast. For display only, replicate block effects were removed within each experiment (limma::removeBatchEffect). Profile correlations (Extended Data Fig. 1c) are Pearson *r* between uncorrected mean log₂-CPM profiles of UV-B and control samples across all 17,089 expressed genes. Principal component analysis (Extended Data Fig. 1d) was performed on the 2,000 most variable genes in the block-corrected log₂-CPM matrix. For Extended Data Fig. 1e, the 10,447 genes DE in at least one 5-day time point were clustered by k-means on their unscaled four-time-point log₂FC vectors, ordered by the time point of maximum absolute mean log₂FC, and plotted as mean ± SE of per-gene z-scores computed from block-corrected log₂-CPM across all 24 samples of the 5-day experiment.

## Author contribution

Conceptualization, C.F.K., J.d.V.; data curation, C.F.K., J.v.S., K.K., and A.R.F.; investigation, C.F.K., J.v.S., K.K., A.R.F., and J.d.V.; experimental design, C.F.K., J.v.S., A.R.F. and J.d.V; experimental work, C.F.K., and J.v.S.; resources, A.R.F. and J.d.V.; writing – original draft, C.F.K., and J.d.V.; writing – review and editing, all authors; visualization, C.F.K., K.K., and J. d.V.; funding acquisition, A.R.F and J.d.V.

## ACKNOWLEDGEMENT

We thank Prof. S. Neugart and René Heise at the University of Göttingen for their support. J.d.V. is grateful for funding by the German Research Foundation (DFG) grants 509535047 (VR 132/10-1) and 569599232 (VR 132/18-1) and the grants 440231723 (VR 132/4-1), 528076711 (VR 132/13-1) within the framework of the Priority Programme “MAdLand – Molecular Adaptation to Land: Plant Evolution to Change” (SPP 2237). J.d.V. further thanks the European Research Council for funding under the European Union’s Horizon 2020 research and innovation programme (Grant Agreement No. 852725; ERC-StG “TerreStriAL”) and the Horizon Europe programme (Grant Agreement No. 101230161; ERC-CoG “StreptoProgram”). C.F.K is grateful for being supported through the International Max Planck Research School (IMPRS) for Genome Science within the framework of the ‘Göttingen Graduate Center for Neurosciences, Biophysics, and Molecular Biosciences’ (GGNB) at the University of Goettingen and the Rahn-Quade Foundation (*Rahn-Quade-Stiftung Förderung zusätzliche Sachmittel* T0381/49228/26). J.v.S. and A.R.F. acknowledge the Max Planck Society for funding.

## SUPPLEMENTARY INFORMATION

**Extended Data Figure 1. Reversible transcriptome responses during recovery after repeated UV-B exposure.** (a) Experimental design. M. endlicherianum cultures were given three 8-h UV-B periods (shaded), each starting 24 h after the previous one (0–8 h, 24–32 h and 48–56 h). Samples were taken at the end of each UV-B period (8, 32 and 56 h; circles) and after a 40-h recovery phase at 96 h (triangle). Time is given in hours since the start of the first UV-B period. (b) Number of differentially expressed (DE) genes between UV-B-treated and time-matched control samples at each time point. Up-regulated genes are shown in orange/black above zero and down-regulated genes in blue below zero; numbers give gene counts. DE genes: genome-based STAR + Salmon / TMM / limma-voom workflow (voomWithQualityWeights, Benjamini–Hochberg adjusted P < 0.01, |log₂FC| > 1). (c) Pearson correlation (r) between uncorrected mean log₂-CPM profiles of UV-B and control samples across all 17,089 expressed genes at each time point. The grey line marks r = 1 (identical profiles). The correlation is lowest at the end of the first UV-B period (r = 0.79) and approaches control levels after recovery (r = 0.96). (d) Principal component analysis of block-corrected log₂-CPM values (replicate effect removed for display only) for the 2,000 most variable genes in the 5-day experiment. Small dots show individual samples (n = 3 per condition and time point). Large symbols show condition means at each time point, joined in time order, with the arrow pointing to the 96-h recovery sample. Control is grey (circles) and UV-B coral (squares). PC1 and PC2 explain 70.2% and 6.5% of the variance. (e) Expression profiles of six gene clusters obtained by k-means clustering (k = 6, set.seed(1)) of the unscaled four-time-point log₂FC vectors of the 10,447 genes DE at one or more time points. Lines show the mean z-score (standardised per gene across all 24 samples from block-corrected log₂-CPM) ± SE over the genes in each cluster; SE bands are mostly narrower than the lines. n gives the number of genes per cluster. Shading marks the UV-B periods, and the grey line marks z = 0.

**Extended Data Fig. 2. Phenylpropanoid-related metabolites in control and UV-B-treated *Mesotaenium* across both time courses.** Heatmap of the 176 phenylpropanoid-related LC-MS features at seven time points from the two experiments: 4 h, 7 d and 14 d from the 14-day experiment (1.5 W m⁻² UV-B for 4 h daily), and 8, 32, 56 and 96 h from the 5-day experiment (1.3 W m⁻² UV-B for 8 h on three consecutive days, then recovery; Fig. 1d). Each cell shows the group mean of normalised abundance (normalisation to sample weight and feature mean; levels I– III pooled; n = 5–9 samples per cell). Each feature (row) is z-scored across all 14 cells, so control and UV-B share one scale, and colours are clipped at ±2. Features are grouped by pathway group (left colour bar and key). Dots mark cells in which the feature was detected in fewer than 50 % of samples. Row labels give the annotation, m/z, retention time (min) and ionisation mode. Bold labels are in-house library matches, and asterisks with square brackets give the SIRIUS/CANOPUS compound class where no structure was assigned (full annotations in Supplementary Table 1).

**Extended Data Fig. 3. The 24 most temporally dynamic phenylpropanoid-related features.** This extends Fig. 5d (top 12) to the top 24 features, ranked by an F-test of the time and UV × time terms (abundance ∼ level + treatment × time; Benjamini–Hochberg q). Lines show the mean ± s.e.m. of normalised abundance for control (green) and UV-B-treated (magenta) cultures, with levels I–III pooled. Dots show individual samples; hollow dots show samples in which the feature was not detected, plotted at 97 % of the feature minimum. The grey line marks a normalised abundance of 1. The 4 h, 7 d and 14 d samples come from the 14-day experiment and the 8–96 h samples from the 5-day experiment. Sampling times are evenly spaced and not to scale. Panel titles give rank, annotation, m/z, retention time, ionisation mode and q. Bold titles are in-house library matches and asterisks denote SIRIUS compound classes. Cinnamic acid (#14) and features #15 and #16 co-elute with phenylalanine at 3.18 min and may partly be in-source fragments.

**Table S1.** Raw and normalized MS data.

