## Supplementary figures and images for "Time-resolved reversible systems responses to UV in a unicellular algal relative of land plants"

### Extended Data Figure 1

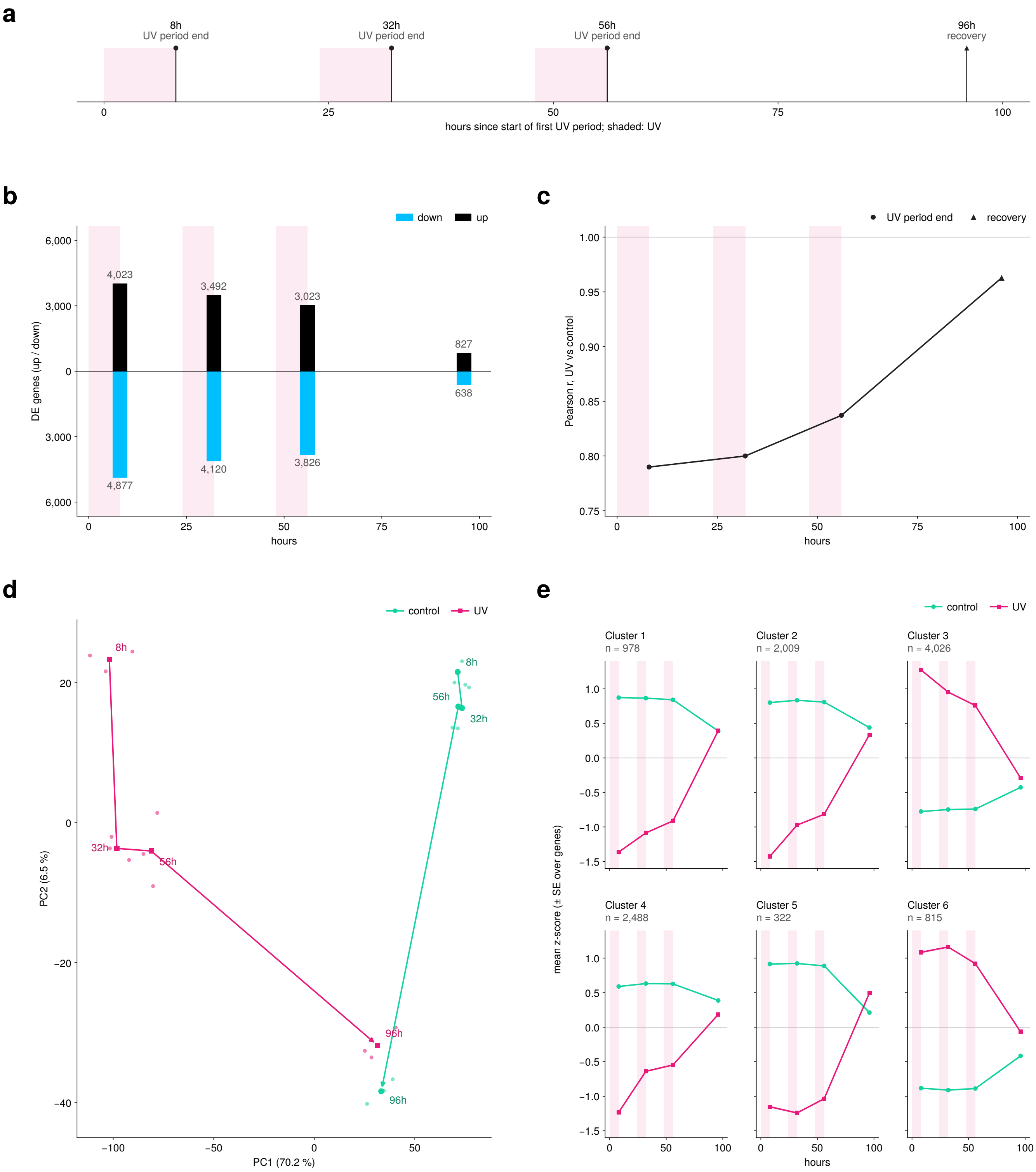


a
8h
UV period end
32h
UV period end
56h
UV period end
96h
recovery
0
25
50
75
100
hours since start of first UV period; shaded: UV

b
down
up
DE genes (up / down)
6,000
3,000
0
3,000
6,000
4,023
3,492
3,023
827
4,877
4,120
3,826
638
0
25
50
75
100
hours

c
UV period end
recovery
Pearson r, UV vs control
1.00
0.95
0.90
0.85
0.80
0.75
0
25
50
75
100
hours

d
control
UV
PC2 (6.5 %)
20
0
−20
−40
8h
32h
56h
96h
8h
56h
32h
96h
−100
−50
0
50
PC1 (70.2 %)

e
control
UV
mean z-score (± SE over genes)
Cluster 1
n = 978
Cluster 2
n = 2,009
Cluster 3
n = 4,026
1.0
0.5
0.0
−0.5
−1.0
−1.5
Cluster 4
n = 2,488
Cluster 5
n = 322
Cluster 6
n = 815
1.0
0.5
0.0
−0.5
−1.0
−1.5
0
50
100
0
50
100
0
50
100
hours
