## Extended Data Figure 2 for "Time-resolved reversible systems responses to UV in a unicellular algal relative of land plants"

### Phenylpropanoid-related metabolites — control vs UV time course

Group means of normalised abundance (levels I–III pooled, n = 5–9 per cell), z-scored per feature. Bold = in-house library match; * = SIRIUS class shown, full structure in table.

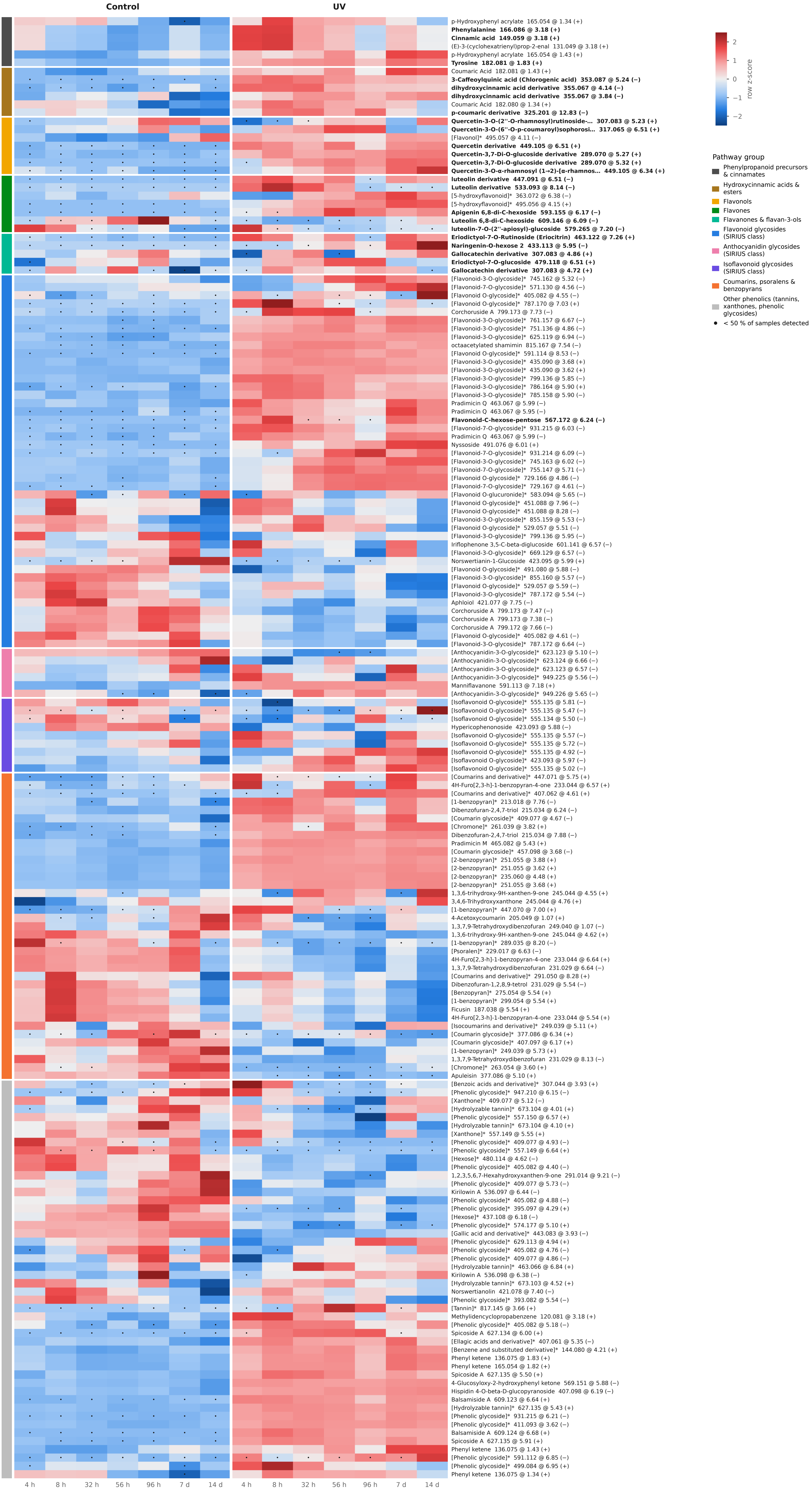
