## Extended Data Figure 3 for "Time-resolved reversible systems responses to UV in a unicellular algal relative of land plants"

### Most temporally dynamic phenylpropanoid-related features (top 24)

Ranked by F-test of the time and UV × time terms (abundance ~ level + treatment × time; BH-adjusted q). Lines = mean ± SEM, levels I–III pooled; dots = individual samples (hollow = not detected, plotted just below the feature minimum). Sampling times evenly spaced, not to scale. Bold title = in-house library match; * = SIRIUS compound class shown.

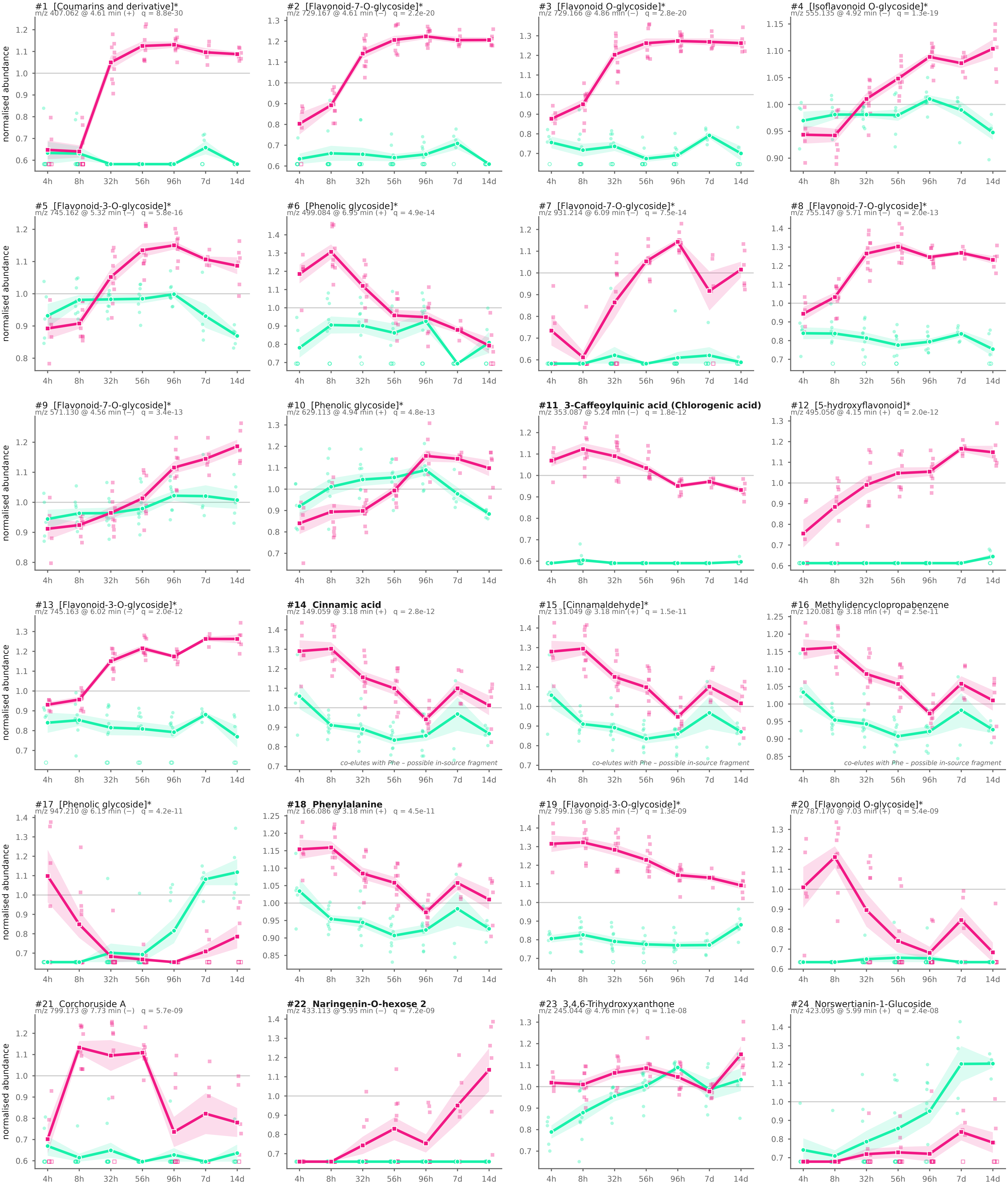
